# Quantifying the Vestibulo-Ocular Reflexes in a Chick Model for Congenital Vestibular Disorders

**DOI:** 10.64898/2026.12.29.777322

**Authors:** Kaya Oguz, Aaditya Srivant Geddam, Kenna D. Peusner, Mathieu Beraneck

## Abstract

The horizontal vestibulo-ocular reflex (hVOR) and ocular counter-roll (OCR) were measured in a chick model of syndromic congenital vestibular disorders (CVDs). The ARO (anterior-posterior rotation of the otocyst) chick was generated by surgical 180° rotation of the otocyst on the right side, producing a sac-like inner ear with missing or truncated semicircular canals on the right (rotated) side and a normal inner ear on the left. Reflexes were recorded in 6–10-day-old chicks. The hVOR probes horizontal semicircular canal function, static OCR investigates utricular function, and dynamic OCR tests vertical canal and otolith function. hVOR gain was reduced 21% during clockwise (CW) head rotation in ARO chicks relative to normal chicks, whereas gain and phase did not differ during counterclockwise (CCW) rotation. Static OCR gain was significantly lower during right-tilt than during left-tilt in ARO chicks, indicating right utricular pathology. However, no group difference was detected in dynamic OCR gain at the frequencies tested, possibly owing to the small number of ARO chicks recorded from. These results revealed a direction-specific hVOR deficit and static OCR directional asymmetry, indicating defective function of the sac-like inner ear.

**NEW & NOTEWORTHY:** The chick model for congenital vestibular disorders (CVDs) forms a phenotypically similar sac-like inner ear on the right side, like CVD patients. The chick model retains ∼80% of horizontal VOR gain during head rotation toward the abnormal ear at frequencies up to 1 Hz. Preliminary static ocular counter-roll (OCR) recordings reveal asymmetry between right- and left-tilt in the chick model, but no significant group difference in dynamic OCR. These results reveal direction-specific vestibular reflex abnormalities in the CVD model.

## INTRODUCTION

The inner ear is a complex labyrinth housing five sensory organs, three cristae ampullares, each flanking an orthogonal semicircular canal and detecting angular acceleration, and two maculae (utricular and saccular), which detect linear acceleration and head tilt. Head rotation moves endolymph within the canals that deflects canal hair-cell stereocilia, generating signals that drive the angular vestibulo-ocular reflex (VOR), whereas linear acceleration and static head tilt deflect the macular hair-cell stereocilia that drive the ocular counter-roll (OCR) (1, 2).

Syndromic congenital vestibular disorders (CVDs) are peripheral vestibular disorders resulting from failure of the semicircular canals to form normally during the first trimester of gestation (3). CVD patients exhibit delayed motor development and lifelong difficulty maintaining posture and balance. Little is known about the vestibular circuitry in CVDs. Vestibular ganglion cell counts are severely reduced (4, 5, 6), but the functional consequences of the malformations on vestibular reflexes remain largely uncharacterized.

Our laboratory developed a chick model of syndromic CVDs by surgically rotating the primordial inner ear (otocyst) 180° on one side at embryonic day 2 (E2), producing a sac-like inner ear phenotypically similar to that of CVD patients. The ARO (anterior-posterior rotation of the otocyst) chick displays balance and gait abnormalities mimicking the vestibular manifestations of pediatric CVDs. Because the VOR relies on a short-latency reflex arc, measuring eye movements evoked by head rotation is the gold standard for determining whether the vestibular sensory organs generate appropriate neural signals. Here, we quantified the canal-dependent horizontal angular VOR (hVOR) and otolith-dependent ocular counter-roll (OCR), finding a direction-specific hVOR deficit and directional asymmetry in the static OCR of ARO chicks, both indicating defective function of the sac-like inner ear.

## MATERIAL AND METHODS

### Animals

Freshly laid, fertile white Leghorn eggs (Gallus gallus) were obtained from the University of Connecticut Poultry Unit (Storrs, CT) and stored at 55 °F (12.8 °C), 60% relative humidity (Vinotemp refrigerator) for up to 5 days before incubation without loss of viability (7). Eggs were incubated at 100–101 °F (37.8–38.3 °C) and 60% humidity in a laboratory incubator equipped with an automatic egg-turning unit (GQF Manufacturing, Sportsman model 1502).

All embryos were staged according to the Hamburger–Hamilton (HH) staging method (8). The ARO chick model is generated by surgical anterior-posterior rotation (180°) of the otocyst (ARO) on the right side, through a small eggshell window *in ovo* at embryonic day 2 (E2). The window was sealed and the operated embryos were returned to the incubator without egg turning until hatching (at E21). A sac-like inner ear with missing or truncated semicircular canals developed on the right, rotated side, resembling the pathology seen in children with syndromic congenital vestibular disorders (CVDs), whereas a normal inner ear formed on the left, contralateral side (7, 9). In some eggs, a window was made in the eggshell at E2, and the eggs were returned to the incubator without egg turning until hatching. No difference was found in VOR gain or phase between normal chicks (n = 17) and those with a window (n = 3), so they were pooled as the normal group. VOR and OCR recordings were performed on normal (n = 20) and ARO hatchlings (n = 9) aged 6–10 days (H6–H10).

### Headpost Implantation

Under 3% isoflurane anesthesia (Covetrus, Inc.), the chick’s head was shaved and a small approximately 10-mm incision was made along the dorsal midline overlying the optic tectum and cerebellum. The skin was retracted and the fascia removed to expose the skull, onto which dental cement (C&B Metabond Quick Kit; Parkell, cat. no. S380) was applied (10) to attach a custom-built 2 × 2 × 4 mm stainless-steel or polylactic acid headpost (Zortrax) aligned on the midline. The incision was sutured closed, and 2% lidocaine cream was applied around it. After surgery, hatchlings were monitored closely during recovery. Body weight was recorded immediately before and after surgery and at 24-h intervals. The headpost remained in place throughout all the experiments.

### Righting Reflex

The righting reflex was tested as previously described (7): the chick was placed on its back in the light and the time to return to standing was recorded over five trials (20–30 s rest between trials). Upright posture, head orientation, and stance width were assessed.

### Chick habituation in the recording set-up

Two recording sessions were performed per day (morning and afternoon), with chicks habituated to the tabletop between sessions that were kept under 10 min. Recordings were performed in the light because in the dark chicks closed their eyes and showed signs of discomfort (vocalizations, wing beating). Recordings in the dark were attempted after the light recordings were completed in the habituated chicks.

### Video-Oculography Recording System

Before recording, the chick was lightly anesthetized with isoflurane to secure the headpost (Fig. 1). Eye movements were recorded with a video-based eye-tracking system (ISCAN ETL-200, 120 Hz) equipped with an infrared source, with the chick standing in a plastic container, its head clamped so that the beak was 30° below the horizontal plane, aligning the horizontal canal with the horizontal plane. Calibration followed Stahl et al., (11), quantifying the corneal-reflection/pupil-center offset by oscillating the platform at 10° or 20°. Variability was 4.07 ± 4.77% (SEM; n = 34 measurements, 3 chicks) and accuracy 97.88%.

**Fig. 1.**
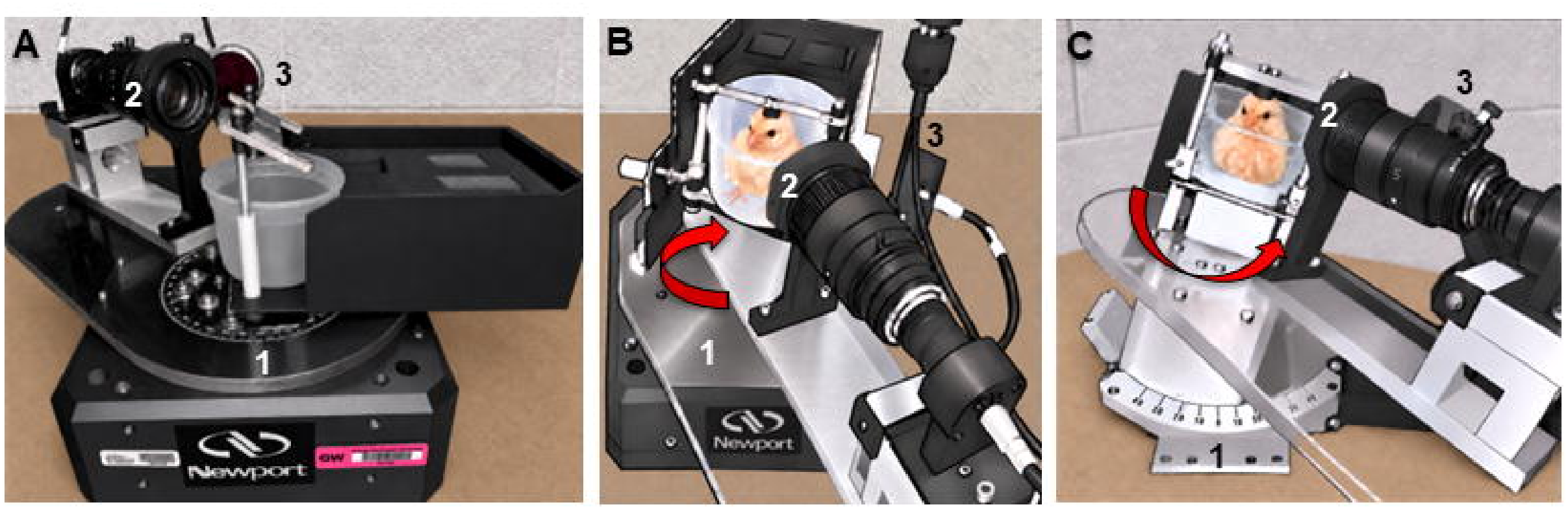
Set-up for recording the VOR and OCR in hatchling chicks. (A) Image of the rotary stage (Newport RGV160 BL-S) used to record the hVOR. (1) rotational stage; (2) infrared camera; (3) infrared light source. (B) Diagram of a hatchling chick standing in a plastic container on the rotary stage. The red arrow indicates clockwise (CW) rotation in the yaw plane. (C) Diagram of a chick on the goniometer stage (Newport BGS50CC) used to record the OCR. The red arrow indicates rotation in the roll plane. In both setups, the camera, infrared light source, and chick are attached to a platform fixed to the stage so that they move together with the stage during stimulation.

### Vestibular stimulation and VOR recording

Platform movements were generated by a rotary stage (Newport RGV160 BL-S; Fig. 1A, B) for yaw rotations or a goniometer stage (Newport BGS50CC; Fig. 1C) for roll tilts, controlled via a CED Power 1401-3A interface and XPS drive. The hVOR was evoked by sinusoidal yaw rotation at 0.2, 0.5, and 1 Hz, with peak velocities < 30°/s (Fig. 1B) (12). Static OCR was measured with stepwise roll tilts from ±5° to ±40° in 5° increments, returning upright between tilts. Dynamic OCR used sinusoidal roll at the same frequencies as hVOR at a constant peak velocity of 20°/s (peak amplitudes of about ±16°, ±6°, and ±3° at 0.2, 0.5, and 1 Hz). Head and eye position signals were sampled at 1 kHz (CED 1401-3A, Spike2) and analyzed offline in MATLAB. Analyses used left-eye recordings, with right-eye recordings in a few sessions confirming conjugate eye movements.

### Data Analysis

Head- and eye-position signals were recorded with a CED system and Spike2 that were transferred to MATLAB. Data processing and analysis were adapted from previous studies (1, 2, 13). Quick phases and eye-closed segments were removed. Gain was measured as the fitted eye-velocity amplitude divided by the fitted head-velocity amplitude. Phase was defined as the head versus eye-velocity difference expressed within ±180°. VOR responses were analyzed separately for CW and CCW rotations. For static OCR, position signals were analyzed without conversion to velocity (14). Eye displacement was defined as the difference between the median eye position before and after each tilt. Static OCR gain was computed per interval as eye displacement/head displacement, as well as direction-specifically from the slope of a regression through the origin of eye versus head displacement (15). Dynamic OCR was analyzed separately for right- and left-tilt. Responses were excluded when variance accounted for (VAF) was < 0.5. The VOR asymmetry index was calculated from the formula: (CCW − CW)/(CCW + CW) across the three frequencies (Fig. 3B), while static and dynamic OCR asymmetry indices were calculated as (Left − Right)/(Left + Right) from matched tilt gains (Figs. 4A, 4B). For all indices, positive values indicated higher CCW or left-tilt gain.

### Paint Fills of the Inner Ear

After the experiments, the temporal bones of 7 of 9 ARO chicks were fixed in Bodian’s fixative for paint-fills (7). Six showed a simple sac-like inner ear and 1 a sac with a single truncated canal. Given the small sample, no correlation between inner ear morphology and VOR could be assessed.

### Statistical Analysis

To verify that gains could be pooled across H6–H10 chicks, values were first analyzed by ANOVA with group, eye, rotation/tilt direction, and frequency as factors (normal, n = 20; ARO, n = 9). VOR gain was then analyzed with linear mixed-effects models (LMMs), with chick identity as a random effect, and group, direction, frequency, and eye as fixed effects. CW and CCW gains were compared separately between groups with Holm-corrected P values (16). Gain and phase were compared between groups with Student’s t test, and CW versus CCW gains within each group with paired t tests (17, 18). Asymmetry indices were computed from paired measurements (19). Static OCR gain was analyzed with an LMM without frequency, whereas dynamic OCR gain and phase was analyzed with an LMM including tilt direction and frequency as fixed effects. Individual gains and right–left asymmetry were compared between normal (n = 8) and ARO (n = 3) chicks with the Mann–Whitney U test, given the small ARO sample.

## RESULTS

### Hatchling Posture and Balance

Qualitative observations revealed that normal hatchling chicks of H6-H10 walked and stood with a narrow foot base and level head, whereas ARO chicks frequently exhibited a wider foot base and right head tilt during both walking and standing. During the righting reflex test in the light, normal hatchlings returned from the supine position to standing in 1.04 ± 0.13 s (n = 16), whereas ARO hatchlings required 0.94 ± 0.08 s (n = 6) (Student’s t test, p > 0.05). However, after performing the righting reflex, normal chicks maintained a level head and normal foot base, but ARO hatchlings showed a persistent right head tilt and wider foot base, as previously reported in H1-H5 ARO chicks (7). The mean body weight did not differ between normal (72.9 ± 7.9g; n = 20) and ARO (67.0 ± 5.3g; n = 9) chicks (Student’s t test, p>0.05).

### Horizontal canal-dependent vestibular-ocular reflex

Raw eye-position traces were recorded from normal and ARO chicks during sinusoidal yaw rotation at frequencies of 0.2, 0.5, and 1 Hz (Fig. 2A_1_-A_3_). Normal chicks showed compensatory eye movements during CW and CCW head rotation, with similar amplitudes in both directions. In contrast, ARO chicks showed reduced eye-movement responses during CW rotation and directional asymmetry. Mean VOR gain was significantly lower in ARO chicks (0.334 ± 0.072; n = 9) than normal chicks (0.422 ± 0.071; n = 12) during CW rotations (Fig. 2B_1,_ LMM; p < 0.05). In contrast, during CCW rotations, VOR gains did not differ significantly between normal and ARO chicks (Fig. 2C_1_; p > 0.05). During both CW and CCW rotation, VOR phase responses were similar between groups at all frequencies tested (Fig. 2B_2_, C_2_). Thus, the major difference between normal and ARO chicks was a 21% reduction in horizontal angular VOR gain during CW rotation.

**Fig. 2.**
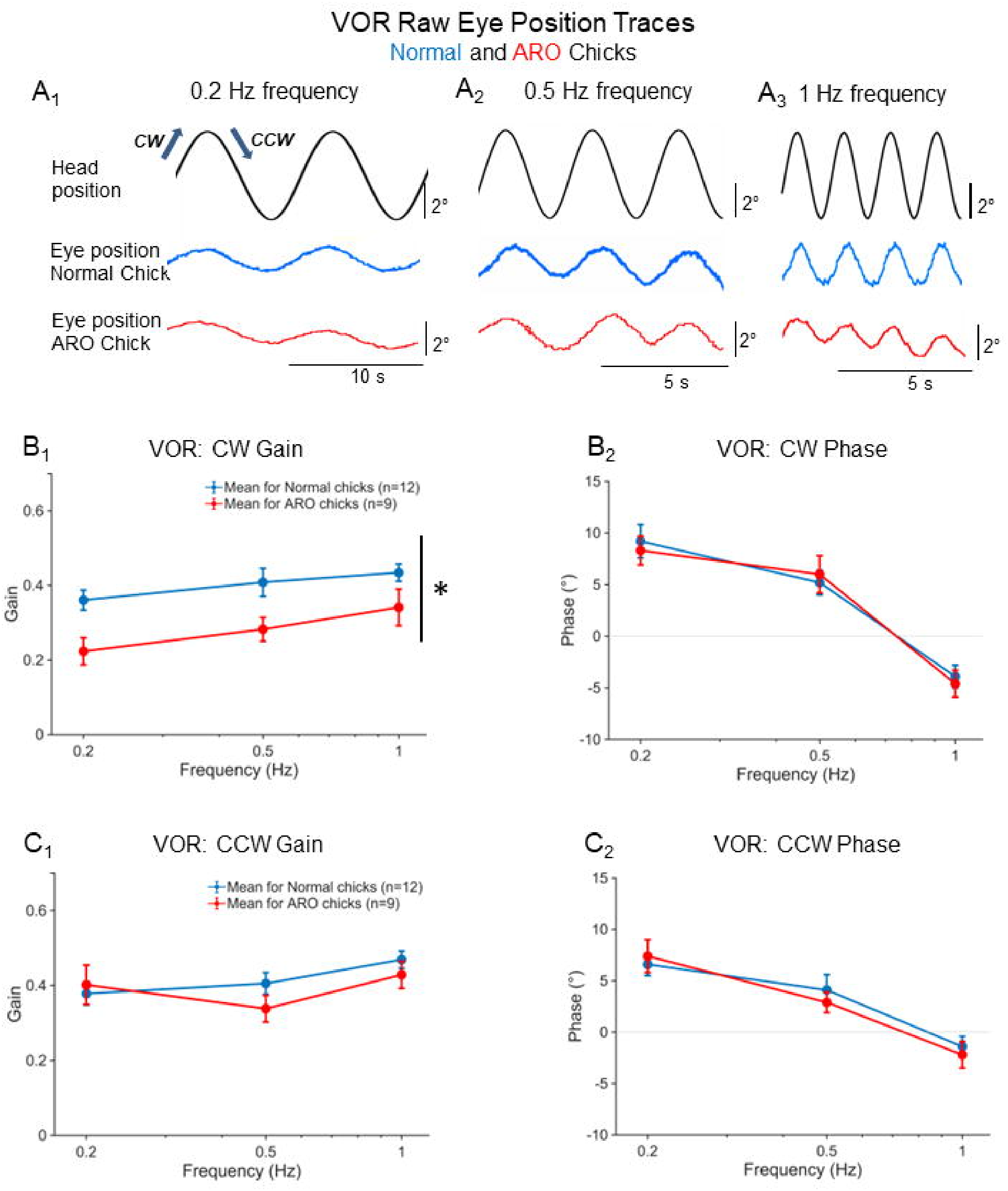
Horizontal VOR (hVOR) gain and phase in normal (blue) and ARO (red) chicks during sinusoidal yaw rotation at 0.2, 0.5, and 1 Hz, in the light. (A_1_–A_3_) Raw head-position (top, black) and eye-position traces from a normal chick (middle) and an ARO chick (bottom) during rotation at 0.2 Hz (A_1_), 0.5 Hz (A_2_), and 1 Hz (A_3_); peak velocity < 30°/s; H8 chick, left eye. Upward deflection of the head-position trace corresponds to CW rotation and downward deflection to CCW rotation of the head (arrows in A_1_). (B_1_, B_2_) Mean hVOR gain (B_1_) and phase (B_2_) during CW rotation (mean ± SEM; H6–H10 chicks). hVOR gain during CW rotation was significantly lower in ARO than in normal chicks (*) (P < 0.05; LMM), whereas phase did not differ between groups (P > 0.05; LMM). (C_1_, C_2_) hVOR gain (C_1_) and phase (C_2_) during CCW rotation. Neither gain nor phase differed significantly between normal and ARO chicks during CCW rotation (P > 0.05; LMM).

To further characterize these responses at the individual level, VOR gains from individual chicks pooled across ages (H6–H10) were plotted together. Individual gain measurements showed variability from H6-H10, but no age-dependent pattern was detected at any frequency (Figs 3A_1_, A_2_). During CW rotation, lower VOR gains were consistently observed in ARO chicks than in normal chicks across all ages (Fig. 3A_1_; LMM; p < 0.05). In contrast, during CCW rotation, individual VOR gains overlapped between normal and ARO chicks, with no significant group difference (Fig. 3A_2_; LMM; p > 0.05).

**Fig. 3.**
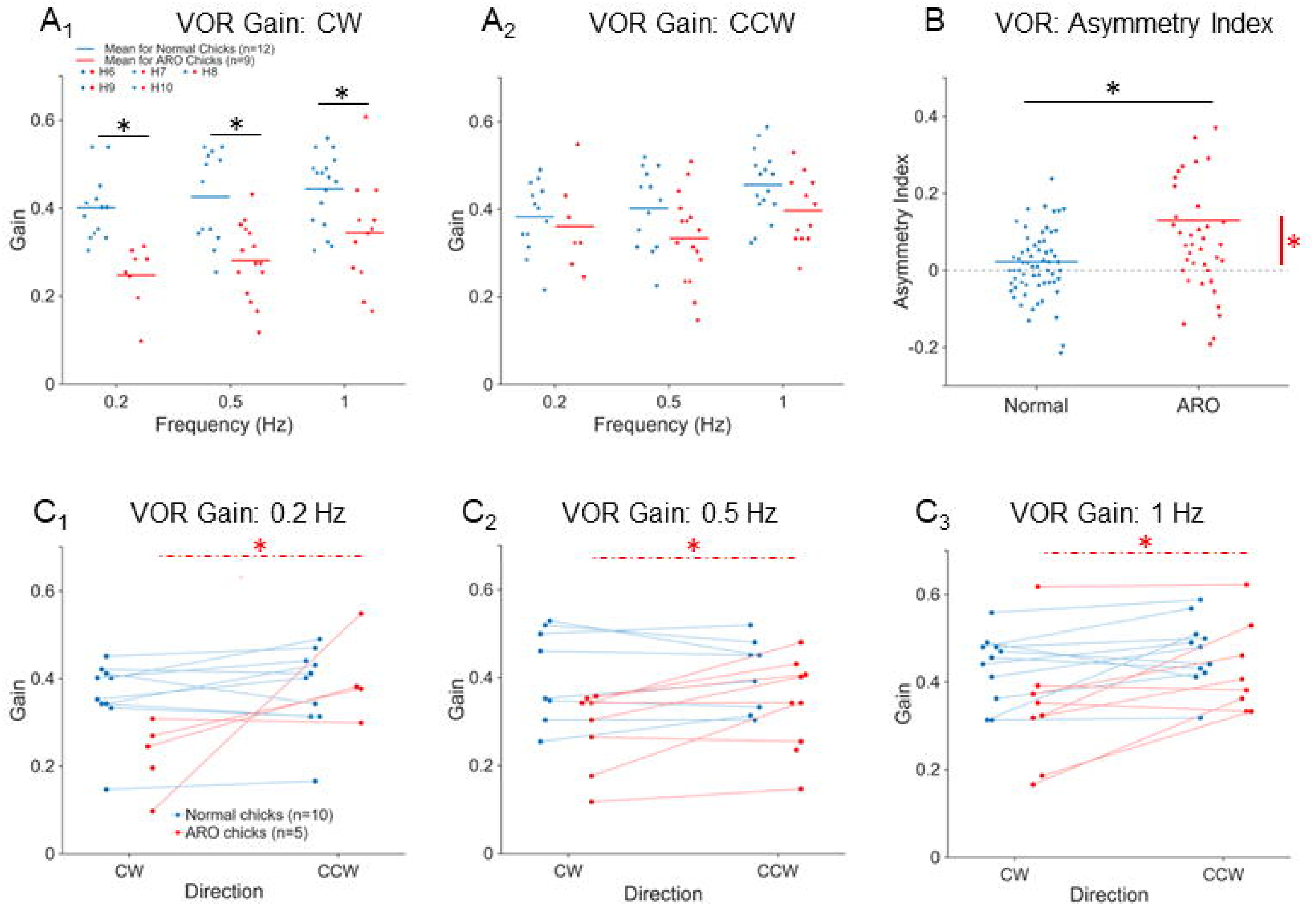
Distribution of individual hVOR gains during CW and CCW rotation at 0.2, 0.5, and 1 Hz, and within-chick CW/CCW asymmetry index, in normal (blue) and ARO (red) chicks. (A_1_, A_2_) hVOR gain during CW (A_1_) and CCW (A_2_) rotation for normal and ARO chicks; left and right eyes, in the light. Different symbols identify chick ages from H6 to H10 days old. Each symbol is the mean gain of one chick, and horizontal, colored lines indicate group means. Gain differed significantly between normal and ARO chicks during CW rotation (*) (P < 0.05; LMM) at all tested frequencies, but not during CCW rotation (P > 0.05; LMM). (B) hVOR asymmetry index, computed as (CCW − CW)/(CCW + CW). Different symbols identify the chick ages, as in A_1_. ARO chicks showed a significant positive asymmetry relative to zero (*) one-sample t test, P < 0.05) and greater asymmetry than normal chicks (Student’s t test, P < 0.05). (C_1_–C_3_) Paired CW and CCW gains at 0.2 Hz (C_1_), 0.5 Hz (C_2_), and 1 Hz (C_3_). Ages H6–H10 were pooled so that each chick contributes one CW and one CCW gain per frequency. Each line represents one chick (left eye, in the light); left end, CW gain; right end, CCW gain. A line rising to the right indicates higher CCW than CW gain, whereas a flat line indicates equal gains. Normal chicks showed similar CW and CCW gains (P > 0.05; paired t test), while ARO chicks showed lower CW than CCW gains (*) (P < 0.05; paired t test).

The VOR asymmetry index was close to zero in normal chicks (+0.013; n = 12), whereas the index for ARO chicks shifted in the positive direction (+0.121; n=9), corresponding to lower gain during CW than CCW rotation (Fig. 3B). The asymmetry index in ARO chicks was significantly different from zero (one-sample t test; p < 0.05) and was greater than in normal chicks (Student’s t test; p < 0.05).

When CW and CCW VOR gains for individual normal chicks were paired together by straight lines at 0.2 Hz (n=10), 0.5 Hz (n=8), and 1 Hz (n=11), mean CW and CCW gains were 0.418 and 0.426, respectively, with no significant CW–CCW difference (Fig. 3C–C, blue lines). However, for gains paired together for individual ARO chicks at 0.2 Hz (n = 5), 0.5 Hz (n = 9), and 1 Hz (n = 8), mean CW gain was 0.296 compared with a mean CCW gain of 0.372, a significant CW reduction (Fig. 3C –C, red lines; paired Student’s t test, p < 0.05). In summary, paired lines for CW/CCW VOR gains in normal chicks were horizontal, indicating similar gains in both directions, whereas lines for ARO chicks rose from left (CW) to right (CCW), confirming higher gains on CCW rotation at the individual level.

### Otolith-dependent static ocular counter-roll reflex

Raw vertical eye-position traces were recorded from normal and ARO chicks during stepwise static roll tilts from ±5° to ±40° in 5° increments, alternating right- and left-tilt and returning to upright between tilts. As previously described in the mouse (1, 20), this pattern evoked an ocular counter-roll reflex in chicks, with the eye reaching to different elevations depending on the tilt direction to maintain horizontal gaze (Fig. 4A1). When static OCR gain was compared within individual normal chicks between right-tilt and left-tilt, no significant difference was detected (n = 13; Fig. 4A_2,_ blue lines; LMM, p > 0.05). However, ARO chicks (n = 3) showed a significant difference between tilt directions, with lower gain during right-tilt than during left-tilt (Fig. 4A_2,_ red lines; LMM, p < 0.05). The distribution of individual static OCR gains was similar between normal and ARO chicks during right-tilt and left-tilt (Fig. 4A_2_). As expected, the asymmetry index was close to zero in normal chicks, but deviated toward positive values in the ARO chicks (Fig. 4A_3_). Overall, no significant difference was detected between normal and ARO chicks in gain at either tilt direction (LMM; p > 0.05), despite the within-ARO right-left asymmetry described above.

**Fig. 4.**
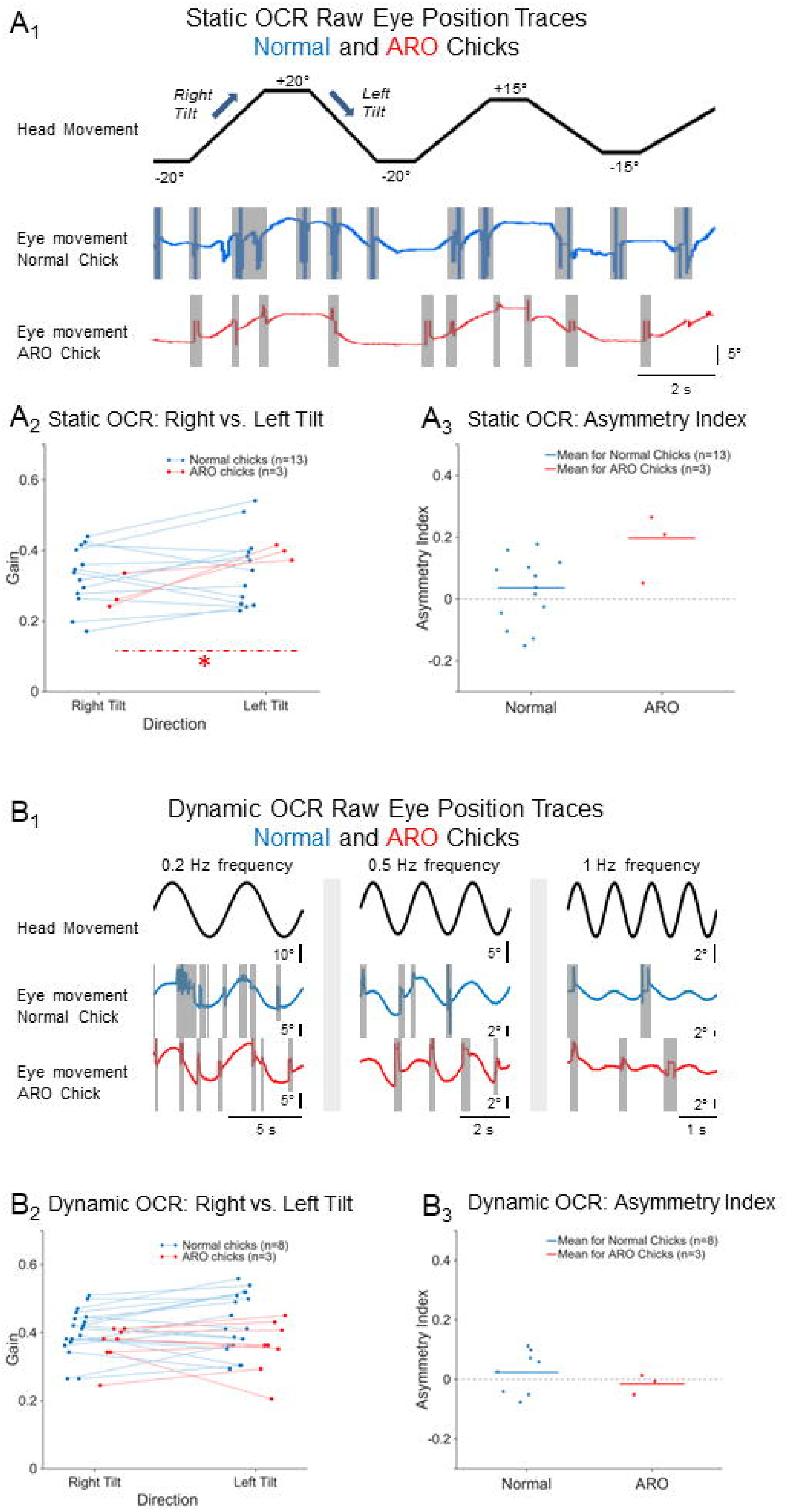
Static (A) and dynamic (B) OCR gain in normal (blue) and ARO (red) chicks, recorded in the light unless otherwise stated. (A_1_) Raw head (table) position (black) and eye position of a normal chick and an ARO chick during stepwise static roll tilts to ±15° and ±20° (H8). Upward deflections of the head-position trace indicate right head tilts and downward deflections indicate left head tilts (arrows). Gray vertical rectangles mark blinks (eye closed or not fully open). Vertical scale bar, 5°; horizontal scale bar, 2 s. (A_2_) Static OCR gains during right and left tilt; each line joins the two gains measured in one chick. Normal measurements include left and right eyes, in the light and in the dark. ARO measurements are from the right eye in the light. (A_3_) Static OCR asymmetry index computed as (Left − Right)/(Left + Right). Each symbol represents one chick; horizontal lines indicate group means. (B_1_) Traces as in A1 during sinusoidal roll at 0.2, 0.5, and 1 Hz (H9 chicks) at a constant peak velocity of 20°/s (peak amplitudes of about ±16°, ±6°, and ±3°, respectively). Frequencies were run as separate blocks in the order 1, 0.5, and 0.2 Hz so the three segments are excerpts displayed side by side in order of increasing frequency and are not continuous. Light gray vertical bands mark interruptions. Normal and ARO traces at different frequencies are from different chicks. Darker gray rectangles mark blinks as in A_1_. Vertical scale bars indicate excursions at 0.2, 0.5, and 1 Hz (head, 10°, 5°, and 2°; eye, 5°, 2°, and 2°). Horizontal scale bars, 5 s, 2 s, and 1 s. (B_2_) Dynamic OCR gain during right and left tilt; each line joins the right- and left-tilt gains of one chick at one frequency (0.2, 0.5, or 1 Hz); B_2_ and B_3_ are recorded from the left eye in the light. (B_3_) Dynamic OCR asymmetry index calculated from matched right- and left-tilt gains of individual chicks, averaged within each chick. Positive values indicate higher left-tilt than right-tilt gain. Horizontal lines as in A_3_. ARO and normal chicks did not differ (Mann–Whitney U test, P > 0.05).

### Combined otolith and vertical canals responses during the dynamic ocular counter-roll reflex

Dynamic OCR gain and phase were measured for normal (n = 8) and ARO chicks (n = 3) at frequencies of 0.2, 0.5, and 1 Hz. Like VOR gain, no age-dependent pattern for OCR gain was detected from H6-H10. Across frequencies and tilt directions, dynamic OCR gain did not differ significantly between normal and ARO chicks (Fig. 4B; LMM; p > 0.05). As for VOR phase, dynamic OCR phase responses were similar between groups for both tilt directions (not shown). Individual OCR gains overlapped considerably between normal and ARO chicks during both left-tilt and right-tilt, with no significant difference (Fig. 4B ; Mann–Whitney U test, p > 0.05). Paired right-tilt and left-tilt gains plotted as straight lines for individual chicks revealed no significant differences at 0.2 Hz (n = 2 normal; n = 2 ARO), 0.5 Hz (n = 8 normal; n = 3 ARO) or 1 Hz (n = 8 normal; n = 3 ARO) (Fig. 4B2; paired Student’s t test; p>0.05). The lines for normal and ARO chicks were mainly horizontal, indicating similar gain responses during right- and left-tilt. Overall, dynamic OCR tilt asymmetry did not differ significantly between normal and ARO chicks (Mann–Whitney U test; p > 0.05).

The dynamic OCR asymmetry index was close to zero in normal chicks (+0.026; n = 8), whereas ARO chicks showed a slight negative asymmetry index (−0.015; n=3), corresponding to slightly higher gain during right-tilt compared to left-tilt (Fig. 4B3). However, the error bars included zero for both groups, and the asymmetry index did not differ significantly between normal and ARO chicks (Mann–Whitney U test; p > 0.05).

## DISCUSSION

This is the first study to record the horizontal vestibulo-ocular reflex (hVOR) and ocular counter-roll (OCR) in the light in an animal model of syndromic congenital vestibular disorders (CVDs), using noninvasive video-oculography. The hVOR gains reported here (0.42 ± 0.07 in normal chicks) are consistent with previous reports of VOR in light gain in chicks younger than two weeks (12, 21). To our knowledge, this is also the first report of OCR in the chick. In ARO chicks, hVOR gain decreased 21% during clockwise (CW) rotation, which stimulates the right ear with the sac-like malformation, whereas gain and phase were preserved during counterclockwise (CCW) rotation, which stimulates the normal left ear. Static OCR gain was likewise lower during right-tilt than left-tilt in ARO chicks, indicating a defective right utricle, consistent with reduced anterior-posterior extent of the right utricle reported in Nissl-stained E13 ARO embryos (7). No group difference was detected in dynamic OCR gain, possibly owing to the small number of ARO chicks in the OCR subgroup (n = 3) in this report. Testing at higher frequencies (1.5–2 Hz) and higher velocities (10–100 °/s), as well as broadband stimulation (22), may reveal additional group differences between normal and ARO chicks.

*Developmental plasticity in animal models*. Overall, these results show that the central vestibular system retains the capacity to drive bilateral compensatory eye movements, despite the malformation affecting one inner ear. ARO chicks preserved approximately 80% of hVOR gain during rotation toward the abnormal ear at frequencies up to 1 Hz. This extends previous behavioral descriptions of balance and gait abnormalities in the ARO model (7) to the level of vestibulo-ocular reflexes. A comparable capacity was reported in Xenopus laevis tadpoles after developmental removal of one otocyst (23). However, the directional asymmetry was opposite in the two models. One-eared tadpoles showed robust responses during rotation toward the absent ear and attenuated responses during rotation toward the intact ear together with delayed phase responses, whereas the ARO chicks showed preserved responses during rotation toward the intact ear and a mild deficit during rotation toward the abnormal ear, and preserved hVOR phase. This discrepancy may reflect the difference between a partially functional malformed ear (ARO chick) and a completely absent ear (Xenopus) or different species and developmental stages. Finally, visuo-vestibular interactions did not compensate for the vestibular deficit in either model. In the one-eared tadpoles, optokinetic stimulation did not augment the aVOR (23), and in the present study the hVOR deficit was observed in the light, with no evidence of visual augmentation of the gain. The underlying plasticity therefore appears to occur largely within the central vestibular pathway.

*The ARO chick as a model of syndromic CVD pathology*. Inner ear malformations in syndromic CVDs are usually asymmetric, even unilateral in some patients (24–27). Because the vestibular system compares signals from both ears, patients with different numbers of canals on each side, as well as patients with unilateral peripheral vestibular pathologies such as superior canal dehiscence (28), unilateral vestibular labyrinthectomy (29), or unilateral vestibular ganglionectomy (29, 30), and ARO chicks (31), all share the common feature of asymmetric vestibular input to the vestibular nuclei. The ARO model also provides the contralateral inner ear as an internal control and offers a direct comparison with postnatal UVG, because both models have been studied in the same neurons, the principal cells of the chick tangential nucleus (e.g., 30, 32, 33), thereby allowing developmental effects of the congenital malformation to be distinguished from the acute effects of an early postnatal lesion.

When the bilateral vestibular epithelia are exposed to ototoxic drugs in mice, VOR gain decreases with preferential loss of type I hair cells without involvement of a specific central or peripheral region of the crista or macula (13). VOR gain remains normal in mice with 80% of the hair cells intact, with a minimal VOR loss when 50% of hair cells remain (2). In CVDs, it would be informative to determine whether hair cell and calyx loss is restricted to specific sensory organs or to specific regions of the vestibular epithelium, which could be addressed by a longitudinal study of the disease progression. It would also be important to investigate loss of second-order vestibular synapses on glutamatergic VOR-projection neurons in the vestibular nuclei, given that glutamatergic neurons in CVDs and other neurodevelopmental disorders are susceptible to hyperexcitability and dendritic degeneration (31, 34, 35).

## ACKNOWLEDGEMENTS

The Authors are grateful to Dr. A Popratiloff for assisting in the statistical analysis of the data, and K Gallagher for contributing to the ARO chick embryo surgeries and paint fills of the inner ear.

## AUTHOR CONTRIBUTIONS

KP and MB conceived and designed research; KO, AG, and MB performed the experiments; KO, AG, KP, and MB analyzed the data, interpreted results of the experiments, prepared the figures.

KP and MB drafted the manuscript; KO, AG, KP and MB edited and revised the manuscript. KO, AG, KP, and MB approved the final version of manuscript.

## Data availability statement

Information and requests should be addressed to the corresponding author, Kenna D. Peusner.

## Ethics (IACUC)

All animal protocols were approved by the Institutional Animal Care and Use Committee (IACUC) at George Washington University.

## AI-use disclosure

AI was used during analysis (script development), statistical analysis (LMM models) and to edit the final version of the text and reduce the number of characters.

